# L-Alanyl-L-Glutamine Has No Impact on Neurological Deficits and Infarct Size in an Acute Mouse Model of Ischemic Stroke

**DOI:** 10.64898/2026.12.18.775397

**Authors:** Sofia M. Stansbury, Changjun Yang, Jonathan Larochelle, Rachel E. Gunraj, John Aaron Howell, Lei Liu, Eduardo Candelario-Jalil

## Abstract

In the brain, glutamine is the principal precursor for glutamate resynthesis through the glutamate-glutamine cycle and an energy source via glutaminolysis. L-Alanyl-L-Glutamine (Ala-Gln) supplementation has demonstrated protective effects against ischemia/reperfusion injury in the liver and heart, raising the possibility of therapeutic benefit in ischemic stroke. We hypothesized that post-ischemic treatment with Ala-Gln confers neuroprotection in a mouse model of ischemic stroke. To establish whether stroke itself perturbs glutamine availability, adult male C57BL/6J mice were subjected to 45 min of transient middle cerebral artery occlusion (tMCAO) or sham surgery, and glutamine and glutamate were quantified in plasma and ipsilateral cerebral cortex. Both plasma and brain glutamine were significantly reduced at 48 h post-tMCAO relative to sham. In a separate cohort, mice underwent 45 min of tMCAO followed by intraperitoneal treatment with vehicle or Ala-Gln (0.1 or 0.5 g/kg) beginning at reperfusion onset, with a second dose 24 h post-tMCAO. Neither dose altered infarct volume, neurological deficit score, or any behavioral measure relative to vehicle. Thus, despite a measurable fall in endogenous glutamine after stroke, post-ischemic Ala-Gln at these doses and on this schedule did not confer neuroprotection, in contrast to its reported benefit in peripheral organs subjected to ischemia-reperfusion injury.

## 1. Introduction

Stroke remains a leading cause of death and of long-term disability worldwide, with a substantial accompanying economic burden. Approximately 85% of strokes are ischemic, which occurs when a vessel supplying the brain becomes occluded [1,2]. At present, the only approved reperfusion therapies are intravenous thrombolysis with a plasminogen activator such as alteplase or tenecteplase, which lyses the clot by degrading fibrin, and mechanical thrombectomy, an endovascular procedure that retrieves the clot with a stent retriever or aspiration catheter [3]. Both are constrained by narrow treatment windows, within 4.5 h of onset for intravenous thrombolysis and up to 24 h for thrombectomy in carefully selected patients with favorable perfusion imaging, and only a minority of patients prove eligible [4]. Given the high incidence and mortality of ischemic stroke, there is a pressing need for adjunctive therapies that address both the initial injury and the secondary cascades that follow [5,6].

The ischemic cascade, initiated when a thrombus obstructs a cerebral artery and regional blood flow falls, offers important insight into the mechanisms of neuronal injury and death after ischemic stroke [7]. This obstruction reduces glucose and oxygen, impairs high-energy molecule production, and disrupts cellular homeostasis, leading to excitotoxicity, oxidative stress, blood-brain barrier (BBB) disruption, apoptosis, and inflammation [8,9]. Energy failure also triggers glutamate release into the extracellular space, where it would normally be taken up by astrocytes and converted into glutamine via the glutamate-glutamine cycle for use in the tricarboxylic acid (TCA) cycle or returned to the glutamatergic neuron [10]. Under ischemic conditions, however, astrocytic glutamate uptake is impaired, so glutamate accumulates in the synaptic cleft and overactivates NMDA receptors, driving calcium influx and free radical formation and culminating in neuronal injury and death [11–13]. Additionally, excess glutamate in the synaptic cleft can overwhelm the astrocytic capacity to clear it efficiently, leading to further excitotoxicity and neuronal injury [14]. Excitotoxicity is not restricted to ischemic stroke; it also contributes to traumatic brain injury (TBI), Alzheimer’s disease, amyotrophic lateral sclerosis (ALS), Huntington’s disease, and Parkinson’s disease, which underscores its continued importance as a therapeutic target [15–19]. Supplementation with glutamine, a conditionally essential amino acid, could serve as a precursor for glutamate synthesis in neurons, helping maintain glutamate balance in surviving neurons and support energy metabolism through glutaminolysis during stroke recovery.

Free glutamine is poorly soluble and unstable in aqueous solution, degrading to glutamate and ammonia, which limits its usefulness as a parenteral supplement. The dipeptide L-alanyl-L-glutamine (Ala-Gln) is considerably more soluble and stable and has been shown to promote intestinal injury repair in mice [20,21]. Furthermore, Ala-Gln has shown effectiveness in alleviating inflammation during acute colitis and lung injury, reducing damage from hepatic ischemia-reperfusion injury, mitigating oxidative stress induced by endotoxemia and critical limb ischemia, and offering protection against myocardial ischemia-reperfusion injury [22–27]. In clinical settings, Ala-Gln supplementation has been shown to reduce postoperative complications in colorectal surgery and shorten hospital stay [28]. Taken together, these observations raise the possibility that Ala-Gln might be neuroprotective after ischemic stroke, whether by replenishing glutamine or by limiting oxidative stress. We hypothesized that post-ischemic treatment with Ala-Gln confers neuroprotection in a mouse model of ischemic stroke.

## 2. Materials and Methods

### 2.1. Animals, Randomization, Blinding, Inclusion and Exclusion Criteria

Adult male C57BL/6J mice (3–4 months old, 28–32 g; Jackson Laboratory, strain #: 000664) were housed five per cage as littermate cagemates in a temperature- and humidity-controlled animal facility with a 12-hour light/dark cycle and *ad libitum* feeding. Animal procedures were approved by the University of Florida’s Institutional Animal Care and Use Committee (protocol #201907934) and in agreement with both ARRIVE guidelines (https://arriveguidelines.org) and the National Institutes of Health Guide for the Care and Use of Laboratory Animals. Care was taken to reduce the number of animals and potential pain and suffering.

Mice were randomly allocated to treatment groups using the GraphPad Prism randomization tool. Surgery, behavioral testing, and infarct quantification were performed by investigators blinded to treatment allocation. We performed an *a priori* sample size calculation using the G*Power v.3.1 software. To estimate the required sample size, we utilized variances from previous studies in the transient MCAO model in from our laboratory to calculate Cohen effect size (*d*) by comparing two independent groups using α=0.05 and β (type II error) 0.2 with a power of 80%. The present study was powered to detect a difference in infarct size of at least 25% between vehicle- and Ala-Gln-treated groups. To achieve statistical significance, we calculated a sample size of *n*=10 per group. Animals were allocated to experimental groups and included in the final statistical analysis following predefined inclusion and exclusion criteria. We confirmed successful MCA occlusion during surgery using laser Doppler flowmetry. Only animals showing a >75% reduction in CBF and a >60% increase in CBF upon filament withdrawal were included in the experiment. Subarachnoid hemorrhage found during euthanasia or premature death were additional exclusion criteria. We excluded one mouse in the vehicle group due to subarachnoid hemorrhage, two animals in the Ala-Gln 0.1 g/kg group and one mouse in the 0.5 g/kg group due to mortality before the endpoint.

### 2.2. Behavioral Tests

#### 2.2.1. Open Field Test

Mice were placed in a chamber with 40 cm edges (Item # 60101, Stoelting, Wood Dale, IL, USA), and movement was recorded for 10 minutes using ANY-maze Software in a partially dark room. During the 10-minute recording, the software analyzed total distance traveled, time spent in the center of the box, and the animal’s travel speed.

#### 2.2.2. Vertical Grid Test

Mice were placed in a vertically oriented apparatus with grid openings that they could grip and climb down [29,30]. Animals were placed at the top of the grid facing downwards. A timer was used to record the time (in seconds) it took the mice to climb to the bottom of the grid. If mice failed to climb down within 60 seconds, fell, or turned around, the trial was repeated. Mice were allowed to acclimate to the vertical grid for the first 2-3 trials. A total of three trials were recorded.

#### 2.2.3. Weight Grip Test

To assess mice’s muscular strength, we measured their ability to hold six sets of weights with increasing mass: 16, 30, 45, 58, 71, and 84 grams, as previously reported [29,30]. Each weight consisted of clips attached to a mesh screen. Mice were held by the base of the tail and lowered to grab the first weight (16 grams) and grasp the mesh screen with their forepaws. Mice were suspended in the air until the weight was cleared from the bench, then held for 3 seconds. If the mouse held the weight for 3 seconds, it was moved to the next heaviest weight. If the mouse dropped the weight before 3 seconds, the time held and the weight achieved were recorded. If the mouse failed to lift a weight over three trials, the mouse was assigned the maximum time and weight achieved, and the test was terminated. A final score was calculated based on the number of weights and seconds held.

#### 2.2.4. Neurological Deficit Score

Neurological function was scored in six domains: body symmetry, gait, forelimb symmetry, climbing, circling, and compulsory circling as we have reported before [30–32]. Each domain was scored from 0 to 4, with 0 indicating no deficit and 4 the most severe deficit, and the six domain scores were summed to give a total score ranging from 0 to 24. This test was done 24 and 48 hours post-MCAO.

### 2.3. Drug Schedule

For the dose-dependent response study, mice received vehicle (0.9% saline) or Ala-Gln at 0.1 or 0.5 g/kg by intraperitoneal (i.p.) injection at the onset of reperfusion and again 24 h later, for a total of two injections. Mice were sacrificed 48 hours post-MCAO.

### 2.4. Transient Middle Cerebral Artery Occlusion (MCAO)

Adult male C57BL/6J mice (3–4 months old) were subjected to focal cerebral ischemia by transient intraluminal occlusion of the right middle cerebral artery (MCA) under isoflurane anesthesia (3% induction and 1.8% maintenance), with core body temperature maintained at 37 °C using a water-recirculating pad connected to the T/Pump (Stryker; model TP700). After a ventral midline cervical incision, a silicone-coated 6-0 nylon filament was advanced through the internal carotid artery 9–11 mm until mild resistance was felt, occluding the MCA, and was left in place for 45 min before withdrawal to permit reperfusion. Successful occlusion and reperfusion were confirmed by laser Doppler flowmetry (>75% reduction in CBF during occlusion and >60% recovery of CBF after filament removal). Sham-operated animals underwent the same surgical procedure without intraarterial filament advancement.

### 2.5. Tissue and Plasma Collection and Processing

Mice were sacrificed at 48 hours for the Ala-Gln dose-response experiment. Animals were sacrificed for glutamine and glutamate concentration and protein measurements at 0 hours (sham), 6 hours, 24 hours, and 48 hours post-MCAO. Animals were deeply anesthetized by i.p. administration of a ketamine/xylazine solution. Once animals were unresponsive, their chest cavities were opened, and blood was collected from the heart and placed into EDTA tubes to prepare plasma. Animals were transcardially perfused with ice-cold 0.9% saline, and brains were removed. The ipsilateral and contralateral cerebral cortex and subcortex were collected and immediately homogenized in radioimmunoprecipitation assay (RIPA) buffer consisting of 50 mM Tris-HCl (pH 7.4), 150 mM NaCl, 5 mM EDTA, 1 mM EGTA, 1% NP-40, 0.5% sodium deoxycholate and 0.1% SDS plus protease and phosphatase inhibitor cocktails (Cat. Nos. 78430 and 78428, respectively; Thermo Fisher Scientific, Rockford, IL).

### 2.6. Protein Quantification

Protein concentration in the resulting tissue homogenates was determined using the Pierce™ BCA assay kit (Cat. No. 23227, Thermo Scientific, Rockford, IL), and samples were aliquoted and stored at −80°C until further use.

### 2.7. Infarct Measurement

Five 1-mm-thick coronal sections were incubated in 2% 2,3,5-triphenyltetrazolium chloride (TTC) in the dark for 30 min at room temperature to delineate the infarct and were then transferred to 4% paraformaldehyde. The brain sections were scanned on the rostral side facing down at 600 pixels per inch using an HP Scanjet G4050. The unstained (white) infarcted region was outlined separately for the cortical and subcortical territories using Adobe Photoshop CS5, and the pixels were converted to mm^2^ to quantify the stroke area in each slice and summed to quantify total stroke volume (mm^3^) as described in our previous publications [29–34]. Infarct measurements were made by an investigator blinded to treatment allocation, and infarct volume was corrected for edema.

### 2.8. Glutamine and Glutamate Assay

Glutamine, glutamate, and total glutamine plus glutamate were quantified in plasma and ipsilateral cortex from sham animals and at 6, 24, and 48 h post-MCAO using the bioluminescent Glutamine/Glutamate-Glo™ Assay (Catalog #J7021, Promega, Madison, WI, USA). For ipsilateral cortex tissue, 5 µg of total protein in Tris buffer was used for the assay. Two 25 µl aliquots were transferred into two wells of a white luminometer 96-well plate, along with 0.125 µl of Glutaminase and 25 µl of Glutaminase buffer. The plate was shaken for 30-60 seconds and then incubated for 30-40 minutes at room temperature. 50µl of Glutamate Detection Reagent was added to the plate, which included 50 µl of Luciferin Detection Solution, 0.25 µl of Reductase, 0.25 µl of Reductase Substrate, 1.0 µl of Glutamate Dehydrogenase, and 1.0 µl of NAD. The plate was then shaken for 30-60 seconds and then incubated for 60 minutes before luminescence was recorded using a plate-reading luminometer. The same methods were used for plasma, except the plasma was diluted 1:50 with Milli-Q water.

### 2.9. Statistical Analysis

Data were analyzed with GraphPad Prism version 9.00 for Mac (GraphPad Software, San Diego, CA, USA). Statistical comparisons of means between two groups were performed using an unpaired Student’s t-test (parametric) or a Mann-Whitney test (nonparametric). Differences in means among multiple groups were assessed by one-way or two-way ANOVA followed by Tukey’s post hoc test. Normality was assessed by the Shapiro–Wilk test before parametric testing was applied. Results are presented as mean ± SEM, and statistical significance was defined as P < 0.05. For the dose-response experiment, the pre-specified primary endpoints were total infarct volume and total neurological deficit score.

## 3. Results

### 3.1. Glutamine Decreases After Ischemic Stroke in Plasma and Ipsilateral Cortex

To assess whether glutamine supplementation via Ala-Gln could be neuroprotective, we investigated changes in glutamine concentrations in plasma and the ipsilateral cortex. Adult C57BL/6J mice were subjected to 45 min of middle cerebral artery occlusion (MCAO) or sham surgery, and plasma and ipsilateral and contralateral cortex were collected at 6, 24, or 48 h post-MCAO. Using the bioluminescent Glutamine/Glutamate-Glo™ Assay, we measured glutamine and glutamate levels in mouse plasma in sham and at 48 hours post-MCAO and found a significant decrease in glutamine concentration and total glutamine and glutamate concentration (Figure 1). We also measured glutamine and glutamate levels in the ipsilateral cerebral cortex of mice in sham and at 6, 24, and 48 hours post-MCAO. We found a significant decrease in glutamine, glutamate, and total glutamine and glutamate concentrations 48 hours post-MCAO compared to the sham group (Figure 2).

**Figure 1.**
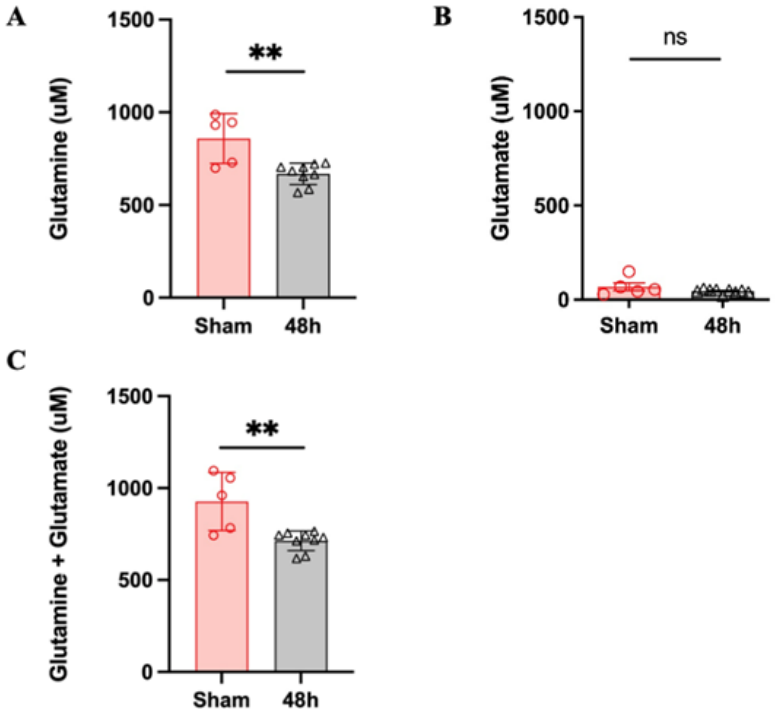
There is a decrease in glutamine concentration in mouse plasma at 48 hours after tMCAO compared with the sham group. **(a)** A decrease in glutamine concentration at 48 hours after tMCAO in adult mice; **(b)** No change in glutamate concentration in plasma at 48 hours after tMCAO; (c) A decrease in glutamine + glutamate plasma concentration at 48 hours after tMCAO. Data represented as mean ± SEM; unpaired two-tailed Student’s t-test; sham n = 5; 48-hour post-tMCAO, n = 9.

**Figure 2.**
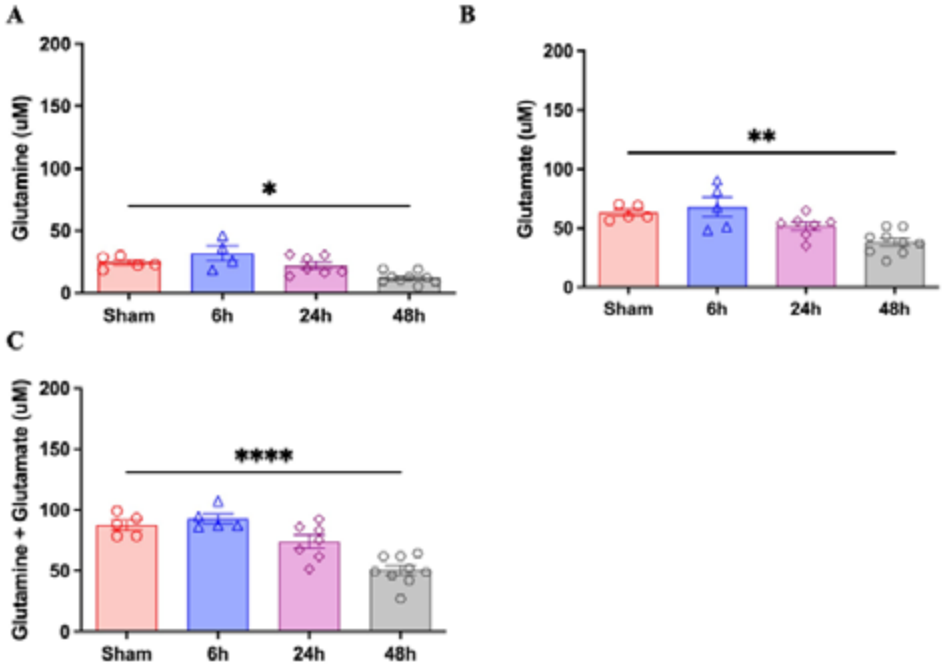
There is a decrease in glutamine concentration in the mouse ipsilateral cerebral cortex at 48 hours after tMCAO compared with the sham group. **(a)** A decrease in glutamine concentration at 48 hours after tMCAO; **(b)** A decrease in glutamate concentration in the ipsilateral cortex at 48 hours after ischemic stroke; **(c)** A decrease in total glutamine + glutamate concentration in the ipsilateral cortex at 48 hours after ischemic injury. Data are represented as mean ± SEM; one-way ANOVA followed by Tukey’s post hoc test; sham n = 5; 6-hour post-tMCAO, n = 5; 24-hour post-tMCAO, n = 7; 48-hour post-tMCAO, n = 9.

### 3.2. Ala-Gln Does Not Reduce Infarct Volume or Improve Functional Outcome After Ischemic Stroke

After finding changes in glutamine concentrations in both plasma and ipsilateral cortex post-MCAO, we wanted to determine if glutamine supplementation using Ala-Gln could be neuroprotective. In the dose-response experiment, adult C57BL/6J mice underwent 45 min of MCAO and received 0.1 g/kg Ala-Gln, 0.5 g/kg Ala-Gln, or vehicle (0.9% saline) at the onset of reperfusion and again 24 h post-MCAO (Figure 3a). We performed behavioral tests before surgery as a baseline and at 24 and 48 hours post-MCAO, including the vertical grid test, weight grip test, and open field test. At 24 and 48 hours post-MCAO, we also measured neurological deficits. After behavioral tests were performed at 48 hours, animals were euthanized, and brain slices of one-millimeter thickness were collected and stained with TTC.

**Figure 3.**
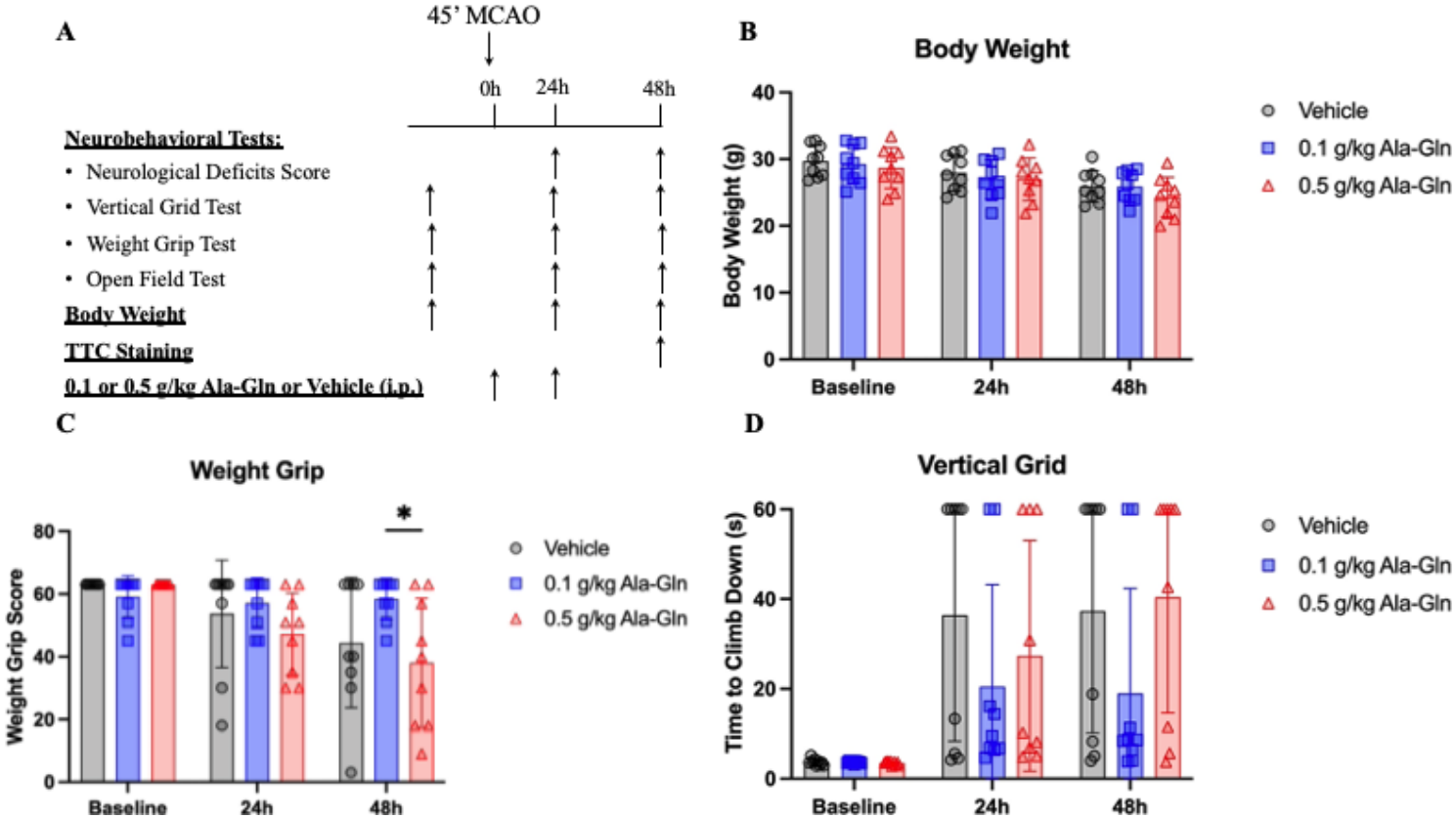
Administration of Ala-Gln (0.1 or 0.5 g/kg; i.p.) at the onset of reperfusion and 24 hours after tMCAO produced no change relative to vehicle in body weight or behavioral performance. **(a)** Schematic of the experimental design; **(b)** No change in body weight; **(c)** Weight grip score; the 0.5 g/kg group scored lower than the 0.1 g/kg group at 48 h, but neither dose differed from vehicle; **(d)** No change in time to climb down in a vertical grid. Data represented as mean ± SEM; two-way ANOVA followed by Tukey’s post hoc test; vehicle n = 9; Ala-Gln at a dose of 0.1 g/kg, n = 8, Ala-Gln at a dose of 0.5 g/kg, n = 9.

We measured the body weight of mice pre-MCAO and 24 and 48 hours post-MCAO for the vehicle and the two treatment groups and found no significant differences between groups at any time point (Figure 3b). To measure motor deficits, we measured each mouse’s grip strength using six weights of increasing mass and assigned a score based on the heaviest weight each mouse could lift (Figure 3c). Grip score did not differ significantly between groups at any time point, with one exception: at 48 h post-MCAO the 0.5 g/kg Ala-Gln group scored lower than the 0.1 g/kg Ala-Gln group. Neither Ala-Gln dose differed from vehicle at any time point. For the vertical grid test, we placed mice at the top of a mesh screen, which they would grip, and we measured how long it took them to climb down (Figure 3d). We found no significant differences between groups at any time point.

In the open field test, we placed the mice in a chamber and measured total distance traveled, travel speed, and time spent in the center. We found no significant differences across treatment groups at any time point, except for time in the center, where mice treated with 0.5 g/kg Ala-Gln spent more time in the center than those given 0.1 g/kg Ala-Gln at 48 h; neither dose differed from vehicle (Figure 4). We also measured neurological deficits at 24 and 48 hours post-MCAO, scoring six domains, including body symmetry, gait, forelimb symmetry, climbing, circling, and compulsory circling, from 0 (no deficit) to 4 (most severe deficit). We found no significant differences in the six assessments for the treatment groups at either 24 or 48 hours post-MCAO, except for circling behavior at 24 hours post-MCAO, in which mice treated with 0.5 g/kg Ala-Gln had a higher neurological deficit score than mice treated with 0.1 g/kg Ala-Gln (Figure 5). Similarly, at 48 hours post-MCAO, mice treated with 0.5 g/kg Ala-Gln had a higher deficit score for forelimb asymmetry than both vehicle (0.9% saline) and 0.1 g/kg Ala-Gln. These differences were limited to single domains at single time points and were inconsistent in direction across tests; in each case, the higher dose performed marginally worse rather than better. Given the number of exploratory comparisons, these findings are most plausibly chance and provide no evidence of a dose-dependent effect of Ala-Gln.

**Figure 4.**
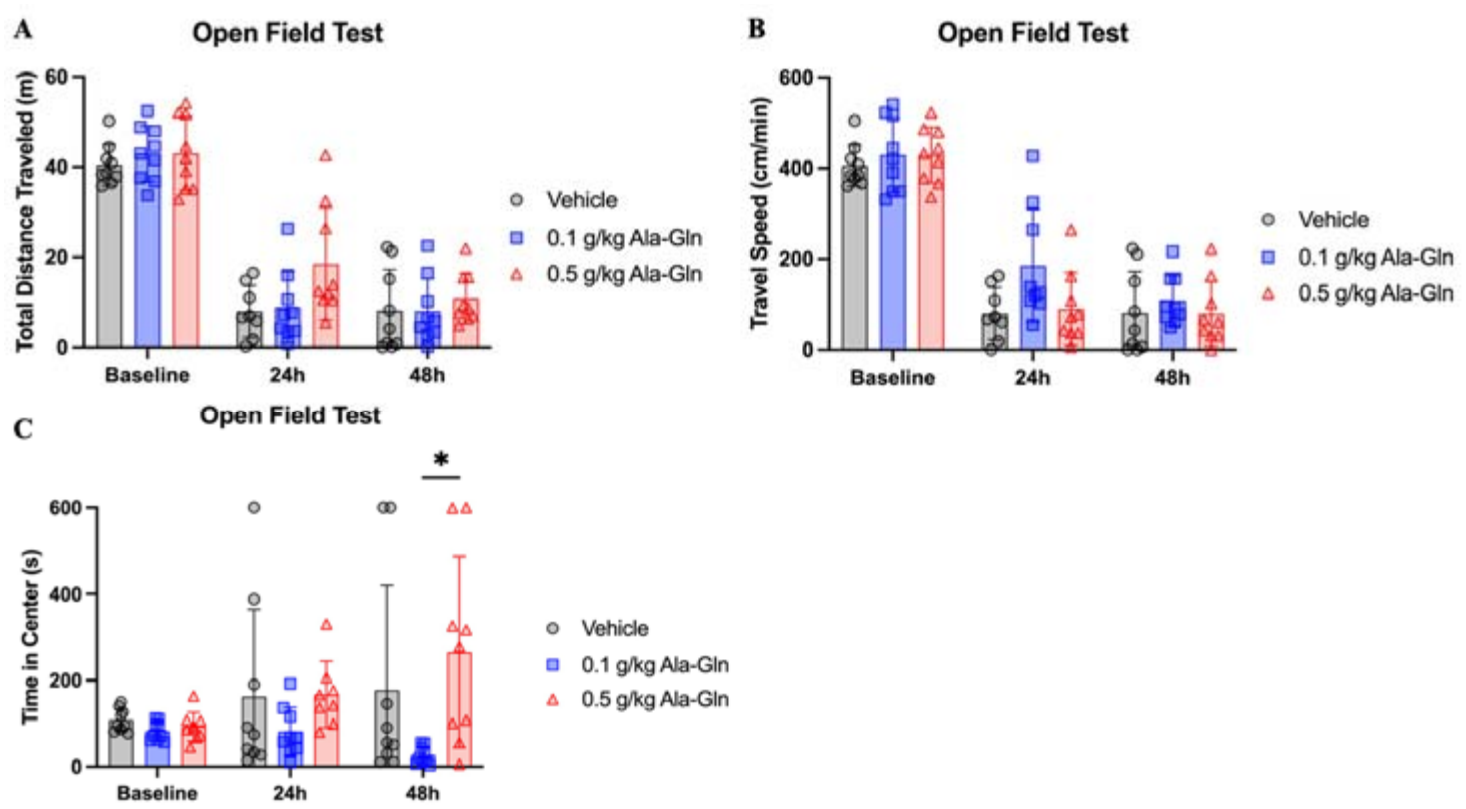
Administration of Ala-Gln (0.1 or 0.5 g/kg; i.p.) at the onset of reperfusion and 24 hours after tMCAO produced no change relative to vehicle in open field behavior. **(a)** No change in total distance traveled; **(b)** No change in travel speed; **(c)** Time spent in the center; the 0.5 g/kg group spent more time in the center than the 0.1 g/kg group at 48 h, but neither dose differed from vehicle. Data represented as mean ± SEM; two-way ANOVA followed by Tukey’s post hoc test; vehicle n = 9; Ala-Gln at a dose of 0.1 g/kg, n = 8, Ala-Gln at a dose of 0.5 g/kg, n = 9.

**Figure 5.**
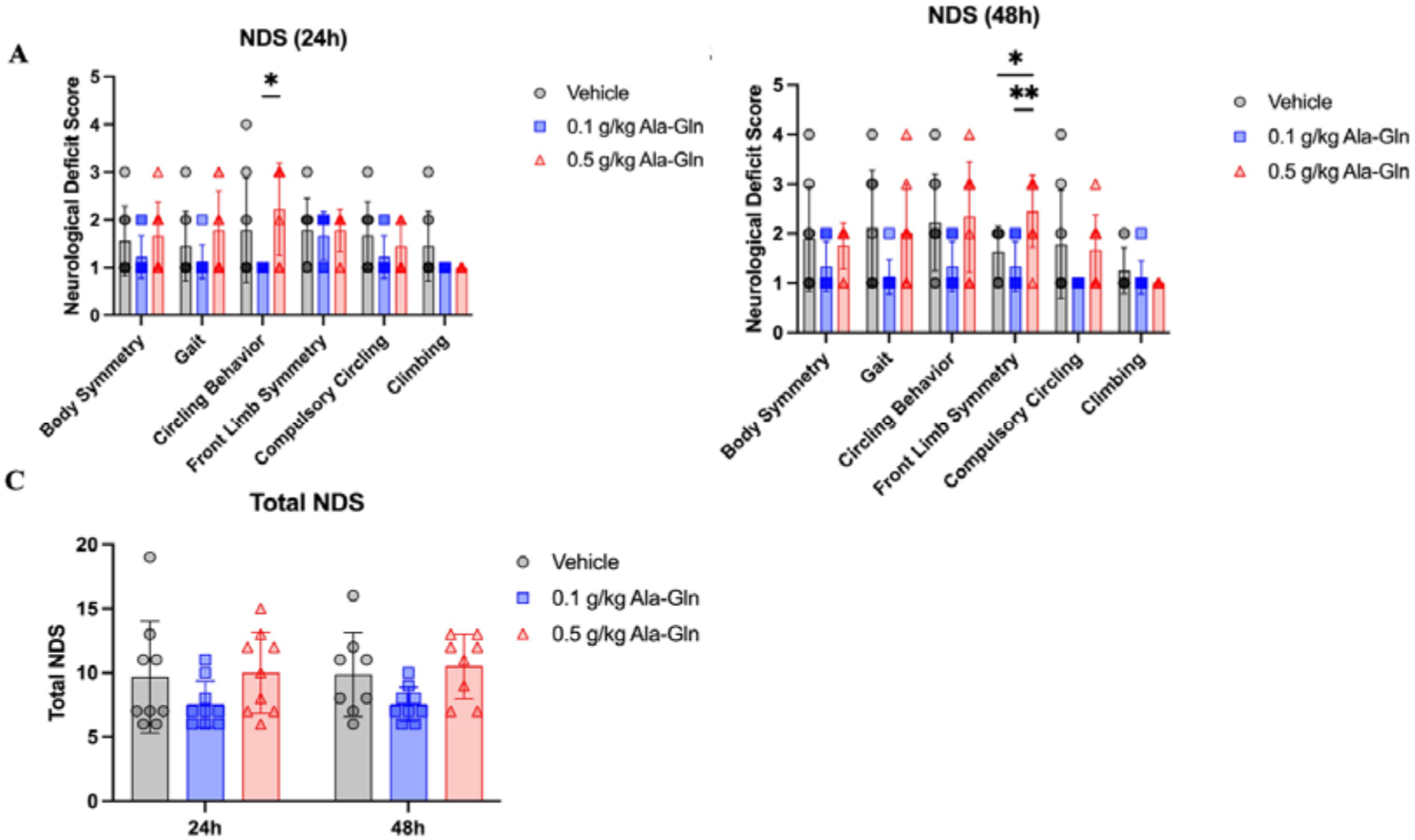
Administration of Ala-Gln (0.1 or 0.5 g/kg; i.p.) at the onset of reperfusion and 24 hours after tMCAO produced no change in total neurological deficit score relative to vehicle. **(a)** Domain-level deficit scores at 24 h; the circling score was higher in the 0.5 g/kg group than in the 0.1 g/kg group; **(b)** Domain-level deficit scores at 48 h; the forelimb asymmetry score was higher in the 0.5 g/kg group than in both the vehicle and 0.1 g/kg groups; **(c)** No change in total neurological deficit score. Data are represented as mean ± SEM; two-way ANOVA followed by Tukey’s post hoc test; vehicle n = 9; Ala-Gln at a dose of 0.1 g/kg, n = 8, Ala-Gln at a dose of 0.5 g/kg, n = 9.

Finally, after performing the behavioral tests at 48 hours, animals were euthanized, and coronal sections of the brain were collected and stained with TTC. We measured the subcortical cortical and total infarcted areas in these TTC-stained sections and found no significant differences between treatment groups or slice-specific differences (Figure 6). At these doses and on this treatment schedule, therefore, Ala-Gln did not reduce infarct size in this model.

**Figure 6.**
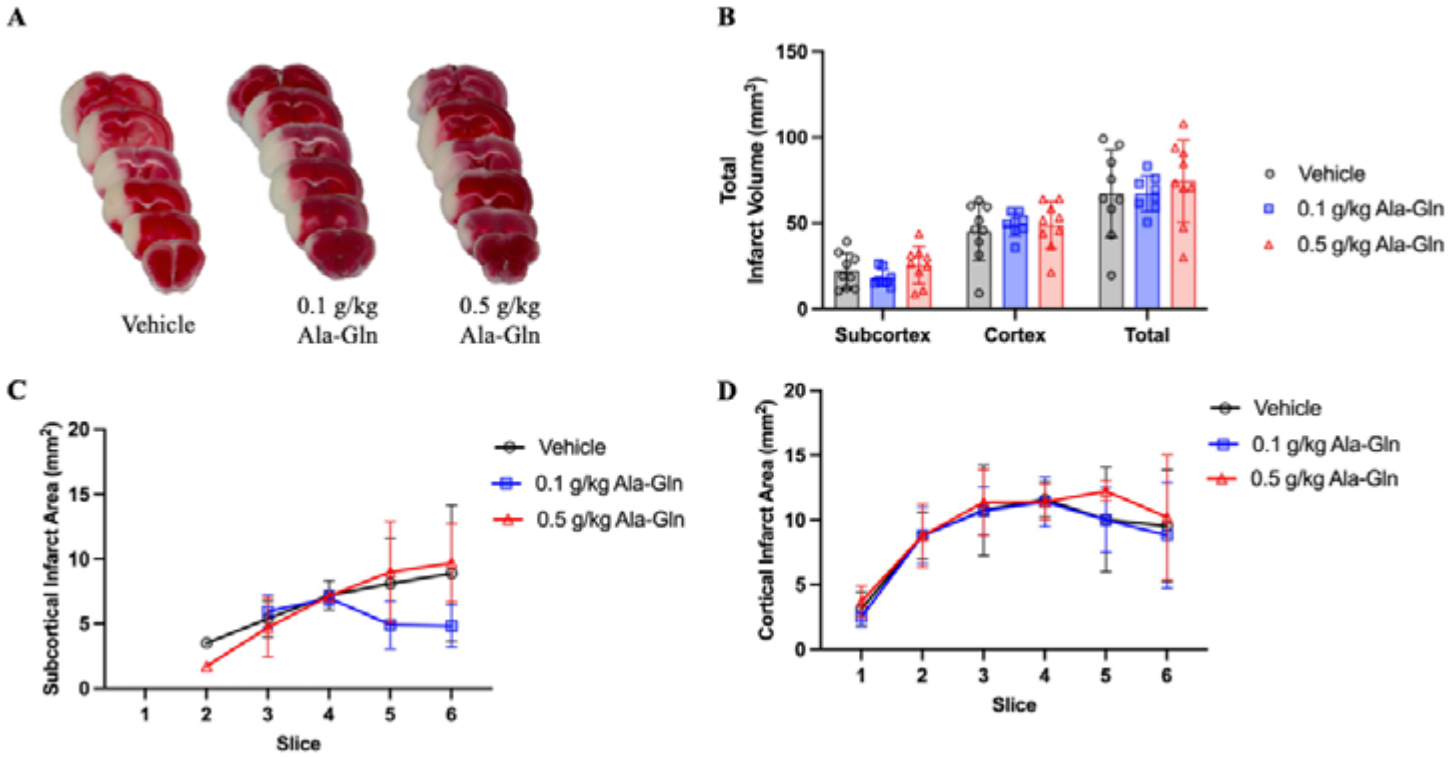
Administration of Ala-Gln (0.1 or 0.5 g/kg; i.p.) at the onset of reperfusion and 24 hours after tMCAO produced no change in infarct size in adult mice. **(a)** No change in cortical infarct area per slice; **(b)** No change in subcortical infarct area per slice; **(c)** No change in total infarct volume at 48h after stroke. Data are presented as mean ± SEM; two-way ANOVA followed by Tukey’s post hoc test; vehicle, n = 9; Ala-Gln at 0.1 g/kg, n = 8; Ala-Gln at 0.5 g/kg, n = 9.

## 4. Discussion

Ala-Gln has been shown to mitigate inflammation in acute colitis and lung injury, reduce hepatic ischemia-reperfusion injury, attenuate oxidative stress induced by endotoxemia and critical limb ischemia, and protect against myocardial ischemia-reperfusion injury [22–27]. Motivated by these previous reports, we investigated the effects of Ala-Gln in an ischemic stroke model in adult mice.

Our results indicate that glutamine levels decrease 48 hours post-MCAO in plasma and the ipsilateral cortex in adult mice. Infarct volume and neurobehavioral outcomes in mice treated with Ala-Gln at 0.1 and 0.5 g/kg were not significantly different from those in vehicle-treated mice. Thus, although ischemic stroke lowers glutamine concentrations in plasma and the ipsilateral cerebral cortex, post-ischemic Ala-Gln did not provide significant neuroprotection in adult mice.

Preconditioning with Ala-Gln has been reported to be neuroprotective in Wistar rat and Mongolian gerbil models [35,36]. The only study to report benefit from treatment begun after the ischemic insult, however, used free L-glutamine rather than the dipeptide [37]. That study gave outbred ICR mice four intraperitoneal injections of 0.75 g/kg, one at the onset of reperfusion and then one daily for three days, a more sustained schedule and a higher dose than the two injections of 0.1 or 0.5 g/kg used here.

Our results differ from all of these reports in dose, route, species, and model, and above all in the timing of administration relative to the insult. Pires et al. infused 0.75 g/kg Ala-Gln into the femoral vein of Mongolian gerbils 30 min before 15 min of bilateral carotid occlusion and found reduced cerebral thiobarbituric acid reactive substances (TBARS), higher glutathione, and fewer pyknotic neurons [35]. Vasconcelos et al. used the same dose and route, administering it 30 min before 30 min of bilateral carotid occlusion in Wistar rats, and reported decreased hippocampal neuronal death, although brain edema was unchanged [36]. More recently, Bakhshaliyev et al. gave Wistar rats two min before 20 min of bilateral carotid occlusion and found lower malondialdehyde and ferric reducing antioxidant power in treated animals [38]. In each case the dipeptide was given before the insult, in a global rather than a focal ischemia model, and the outcome measures were oxidative stress biomarkers and histological neuronal counts. To our knowledge, the current study is the first to ask whether Ala-Gln protects the brain when treatment begins after the ischemic insult, a clinically relevant treatment schedule, and the first to evaluate the effects of Ala-Gln on infarct volume and behavioral endpoints in focal cerebral ischemia in mice.

Previous literature frequently treats free glutamine and Ala-Gln as interchangeable glutamine donors. They are not pharmacologically equivalent. Ala-Gln is a prodrug that must be hydrolyzed by peptidases before glutamine becomes available, so an equivalent glutamine load appears more slowly and at a lower peak concentration than after free glutamine. Hydrolysis also liberates alanine in equimolar amounts, imposing an amino acid load that free glutamine does not. Hydrolysis of the dipeptide largely occurs in plasma and peripheral tissue. Thus, the cerebral endothelium encounters free glutamine, whereas any intact dipeptide reaching the cerebral circulation would require a transport route across the BBB that has not been characterized.

Ala-Gln is a dipeptide reported to reduce oxidative stress in peripheral tissues, and it has been proposed that glutamine delivered in dipeptide form reaches the brain parenchyma. Whether Ala-Gln itself crosses the BBB in quantities sufficient to raise brain glutamine has not, to our knowledge, been established. Quantitative data from patients suggest that even a successful increase in Ala-Gln plasma levels translates poorly into brain glutamine. Ronne Engström et al. administered Ala-Gln to ten neurointensive care patients and measured cerebral interstitial amino acids by intracerebral microdialysis. Blood glutamine rose to a median of 2.14 times baseline, whereas interstitial brain glutamine rose only to 1.21 times baseline, and interstitial glutamate did not change significantly [39]. These findings imply that the modest and transient rise in plasma glutamine expected from two intraperitoneal doses of Ala-Gln may have altered brain glutamine very little.

Our findings therefore do not reproduce the protection reported in earlier models. This study also suggests that potential neuroprotective effects of Ala-Gln can be sensitive to species, dose, route, and timing of administration relative to the brain ischemic insult. Independent replication across laboratories and models, with pre-specified endpoints and adequate power, remains essential before glutamine-based strategies are advanced further.

### 4.1. Limitations

Our study has several limitations. The most important is that we did not establish target engagement. Although we documented a fall in plasma and cortical glutamine after tMCAO, we did not measure glutamine or glutamate after Ala-Gln administration, and we therefore cannot show that the doses used raised brain glutamine levels. Second, only two doses (0.1 and 0.5 g/kg) and a single two-injection schedule were tested. Third, only young adult male mice were studied, so the findings cannot be generalized to females or to aged animals, in which both stroke outcome and the post-ischemic inflammatory response differ. Fourth, outcomes were assessed only at 48 h, which captures acute injury but not delayed tissue loss or long-term functional recovery. Fifth, we tested only post-ischemic administration, so our data say nothing about whether Ala-Gln preconditioning, the only schedule shown to protect the brain in previous work, would be effective against focal ischemia. Finally, because Ala-Gln delivers alanine as well as glutamine, this design cannot separate the contributions of the two amino acids; a free L-glutamine comparator arm would be required to establish whether the difference between our findings and those of Luo et al. [37] reflects the molecule, the dose, the treatment schedule, or the mouse strain, since that study used outbred ICR mice rather than C57BL/6J.

## 5. Conclusions

Ischemic stroke produced a significant decrease in glutamine concentrations in plasma and ipsilateral cortex in adult male mice. Post-ischemic treatment with Ala-Gln at 0.1 or 0.5 g/kg, given at the onset of reperfusion and again 24 h later, did not reduce infarct volume or improve neurological outcomes at 48 h. These results do not support Ala-Gln as a neuroprotectant under the conditions tested, and they indicate that the protection reported in peripheral ischemia-reperfusion models and in earlier gerbil and rat preconditioning studies does not translate straightforwardly to post-ischemic treatment in the mouse. Whether a higher dose, a preconditioning schedule, or an intravenous route would yield different results remains open.

## Author Contributions

Conceptualization, E.C.J; methodology, S.S., C.Y., E.C.J, L.L., J.A.H., R.G., and J.L.; software, S.S..; validation, E.C.J, C.Y., and S.S.; formal analysis, E.C.J, C.Y., and S.S.; investigation, S.S., C.Y., E.C.J, L.L., J.A.H., R.G., J.L.; resources, E.C.J, C.Y., and S.S.; data curation, S.S., C.Y., E.C.J, L.L., J.A.H., R.G., J.L.; writing—original draft preparation, S.S. and E.C.J.; writing—review and editing, S.S., C.Y., E.C.J, L.L., J.A.H., R.G., J.L.; visualization, C.Y., S.S., and E.C.J.; supervision, C.Y. and E.C.J.; project administration, E.C.J.; funding acquisition, E.C.J. All authors have read and agreed to the published version of the manuscript.

## Institutional Review Board Statement

All animal procedures were approved by the Institutional Animal Care and Use Committee of the University of Florida (protocol #201907934) and were carried out in accordance with the NIH Guide for the Care and Use of Laboratory Animals and the ARRIVE guidelines.

## Data Availability Statement

The data presented in this study are available from the corresponding author upon reasonable request.

